# Recoding Explorer: a web-based resource for visualizing cephalopod RNA edit sites across protein orthologs

**DOI:** 10.64898/2026.12.02.770626

**Authors:** Mary Couvillion, Samara L. Reck-Peterson, Kavita J. Rangan

**Author notes:** Correspondence: K.J.R.; S.L.R-P.

## Abstract

RNA editing produces tens of thousands of nonsynonymous codon changes in cephalopod transcriptomes, generating amino acid substitutions throughout the proteome. These substitutions are dynamically regulated and can alter protein function, suggesting that recoding sites may highlight functionally important residues in conserved proteins. However, using these sites to identify candidate functional residues requires identifying orthologs, assessing sequence conservation, and mapping sites onto protein domains and structures. Here, we present Recoding Explorer, a web-based platform that automates this workflow. Users can map cephalopod recoding sites onto the domain architectures and predicted structures of orthologous proteins from model species. Recoding Explorer combines published datasets from six cephalopod species with a comprehensive temperature-responsive editome from California market squid exposed to 6°C, 12°C, and 20°C water. From sequencing of 6-7 whole hatchlings per temperature condition, we identified over 150,000 edit sites in putative coding regions, around two-thirds of which produce nonsynonymous codon changes. About 30% of these nonsynonymous sites are temperature responsive, with most showing increased editing in the cold. Recoding Explorer is available at: https://dopalrecoding.shinyapps.io/dopalrecodingshiny/ and facilitates the use of cephalopod recoding sites to prioritize protein residues for functional study.

## Main Text

Adenosine to inosine (A-to-I) editing of mRNAs can diversify protein sequences without altering the genome^1^. In animals, A-to-I RNA editing is catalyzed site-specifically by adenosine deaminases acting on RNA (ADARs)^2^. When editing occurs in coding regions, inosine is interpreted as guanosine by the ribosome, resulting in amino acid substitutions in the encoded protein^3^. This type of editing, termed recoding, is relatively rare in most animals^4^. Cephalopods, however, recode their transcriptomes extensively, with tens of thousands of recoded sites distributed across ∼60% of protein-coding transcripts^5^. Recoding in cephalopods generates context-dependent protein variants in different tissues, and recent work from our group and others has shown that RNA editing in cephalopods is dynamically regulated in response to environmental temperature^6,7^. Only a handful of recoded proteins have been functionally characterized, but these studies demonstrate that recoding can substantially alter protein function across diverse protein classes, including ion transporters^8–10^, microtubule-based motor proteins^6^, and ubiquitination machinery^3^.

Recoding frequently occurs in conserved residues. We previously proposed that the extensive recoding observed in cephalopods provides a unique framework to interrogate the functions of conserved residues^6^. Recoded sites represent naturally occurring amino acid substitutions that are tolerated, or potentially beneficial, *in vivo*. Unlike disease-associated mutations, which are typically deleterious, these substitutions may reveal adaptive variation. Focusing on recoding of conserved residues provides a strategy to prioritize sites of interest and enables direct functional evaluation in orthologous proteins. Our previous work on the microtubule motor protein kinesin-1 showed that recoding of conserved residues in the squid ortholog increases microtubule affinity^6^. Introducing the same substitutions into human kinesin-1 resulted in a similar effect, indicating that recoding at conserved sites can reveal specific amino acid substitutions capable of modifying conserved protein functions. Many of these sites recoded in kinesin-1 had not been previously characterized, suggesting that recoding can point to functionally impactful substitutions not easily predicted by sequence or structure.

The use of recoding as a discovery framework is limited by the difficulty in mapping recoding sites onto conserved proteins of interest. Analysis is time-consuming as it requires identifying orthologs, assessing sequence conservation, mapping edits onto protein domains, and visualizing sites in a structural context. To address this bottleneck, we have created Recoding Explorer, a web-based platform for visualizing cephalopod recoding sites across conserved proteins (https://dopalrecoding.shinyapps.io/dopalrecodingshiny/). Recoding Explorer automates these steps in one interface to enable researchers from diverse fields to instantly map recoding sites onto the domain architectures and predicted structures of proteins of interest. Recoding Explorer integrates published datasets with our new editome dataset from California market squid (*Doryteuthis opalescens*) exposed to three different temperatures of seawater. This resource is intended as a discovery platform for exploring protein function and structure through the lens of naturally occurring recoding variation.

## Results

### Constructing a transcriptome and editome for California market squid

RNA recoding in cephalopods is dynamic. Editing sites and levels vary across tissues, individuals, and environmental conditions^6,11^. Temperature has emerged as an important variable that alters editing transcriptome-wide^7^. We therefore sought to generate a reference dataset that captures both a large repertoire of recoding sites as well as temperature-associated variation in editing. To do this, we focused on the California market squid, *Doryteuthis opalescens*. This species lives along the Pacific coast and experiences a broad temperature range in its natural environment^12^. To sample the widest possible set of editing sites, we sequenced whole hatchlings exposed to a range of ecologically relevant temperatures (Figure S1A).

Animals were exposed to seawater at 6°C, 12°C, and 20°C for 24 hours, followed by RNA sequencing (Table S1). This timepoint was chosen based on our previous work in *D. opalescens*, which showed that editing levels in kinesin-1 change significantly within 24 hours in response to ocean temperature^6^. Sequencing data from all temperatures were pooled and assembled using Trinity^13^ to generate a reference transcriptome representing transcripts expressed across the full experimental temperature range. Transcriptome completeness was assessed using BUSCO^14^, which identified 88.1% complete (32.1% single-copy, 56% duplicated), 3.1% fragmented, and 8.8% missing orthologs. We then filtered the transcriptome by applying abundance thresholds and retaining only the longest isoform per gene. Putative open reading frames (ORFs) were predicted using TransDecoder, and transcripts were annotated by BLAST^15^ search against the Uniprot SwissProt database^16^.

We next defined a high-confidence reference editome across the same temperature range (Figure S1B). We performed matched RNA sequencing and DNA sequencing for one individual per temperature condition (6°C, 12°C, and 20°C) to enable discrimination between genomic variants and RNA editing events. Each animal was bisected at the collar; the anterior portion was used for RNA sequencing and the posterior portion was used for DNA sequencing. RNA and DNA reads were aligned to the reference transcriptome and pooled, then variant positions were identified using REDItoolsv2^17^. We then filtered these data to retain only sites supported by at least five invariant DNA reads and ten RNA reads. Edit sites were called if they were supported by at least three variant RNA reads and an editing frequency of ≥0.1%. To focus on editing in mRNAs, we retained only sites present in Trinity contigs containing a putative ORF. This approach yielded a reference set of RNA edit sites spanning the temperature range of interest to enable downstream cross-temperature comparisons of editing levels across the transcriptome.

The resulting reference editome displayed a predominance of A-to-G mismatches, consistent with widespread A-to-I editing described in other cephalopod species (Figure 1A). We identified 209,116 edit sites, of which 153,289 sites were located within putative coding regions. Among coding region edits, 66% resulted in nonsynonymous codon changes (Figure 1B). Nonsynonymous edits displayed significantly higher editing levels compared to synonymous edits (Figure 1C). Gene Ontology^18^ (GO) enrichment analysis^19^ of recoded genes revealed significant enrichment for proteins involved in transport, cytoskeletal, and neuronal functions (Figure 1D, Tables S2-3), consistent with previously reported GO analyses of biological processes targeted by recoding in other cephalopod species^4,6,20^.

**Figure 1.**
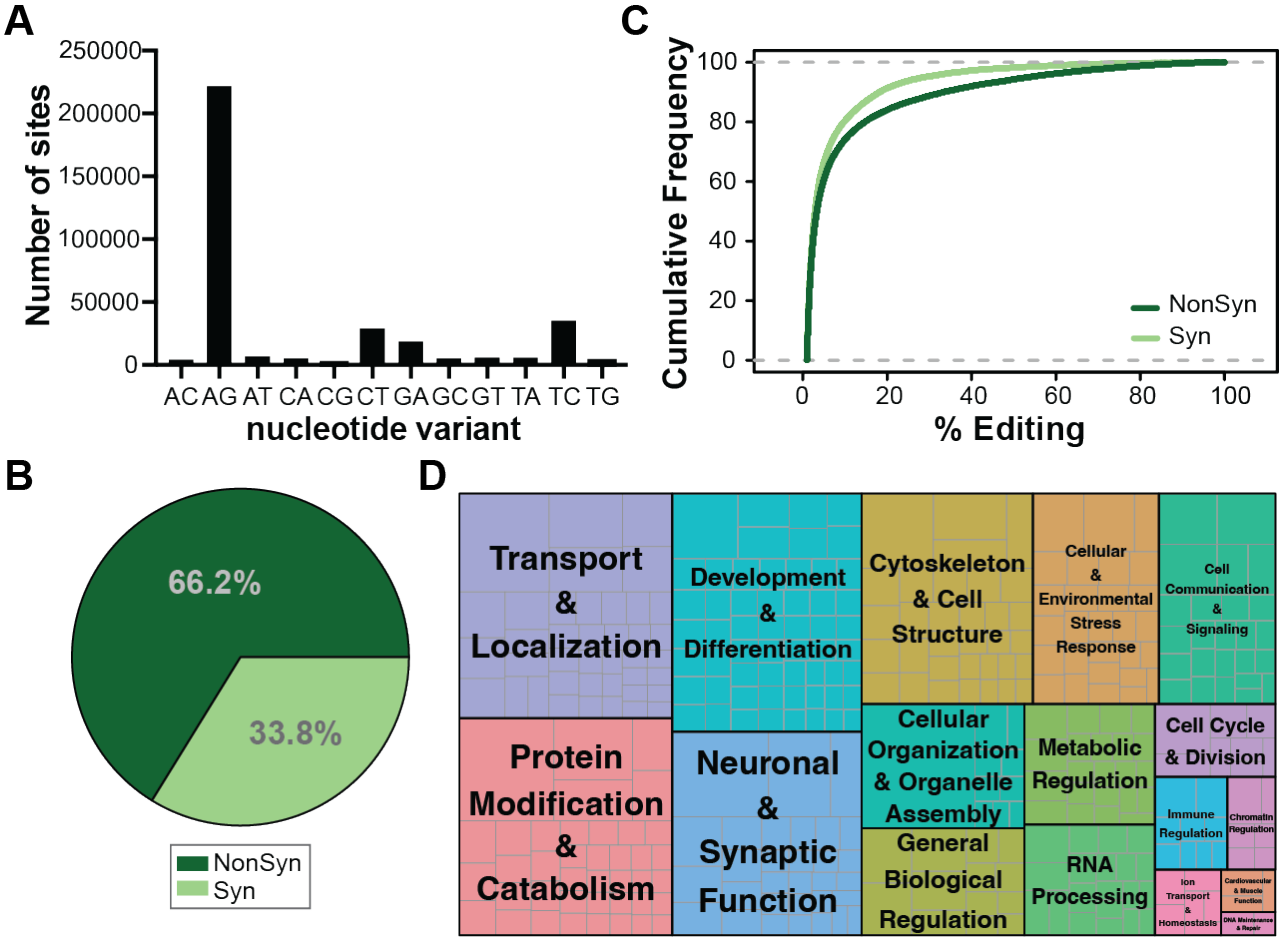
RNA editing in *Doryteuthis opalescens*. **A**. Number of sites with each nucleotide variant detected using REDItools (v2) after the following criteria were applied: ≥10 RNA reads and ≥5 invariant DNA reads supporting the position, and at least ≥3 variant reads and ≥0.1% variant frequency. **B**. Percentage of editing sites predicted to produce nonsynonymous or synonymous codon changes among transcript contigs containing a putative open reading frame. **C**. Cumulative distributions of editing frequencies for sites resulting in nonsynonymous (dark green) or synonymous (light green) codon changes. Distributions were compared using a two-sided Wilcoxon rank-sum test (p < 2.2e-16). **D**. Semantic similarity-based visualization of enriched Gene Ontology biological process terms identified by gene set enrichment analysis (GSEA; p < 0.01) of genes containing at least one nonsynonymous edit site compared to the background set of all genes identified in the transcriptome. Related GO terms were grouped according to semantic similarity. The complete list of enriched terms and semantic grouping are provided in Table S2 and S3.

### RNA recoding is globally responsive to temperature in California market squid

We next characterized differential RNA editing in response to environmental temperature from animals acutely exposed to 6°C, 12°C, or 20°C water for 24 hours (Figure S1C and 2A). Whole hatchling RNA-sequencing was performed on 6-7 individuals per temperature condition across two independent wild collections. We quantified editing levels from each sample at sites defined in the reference editome. For differential RNA editing analysis, we focused on sites resulting in nonsynonymous codon changes with at least 1% editing frequency in any sample, corresponding to 43,765 sites. Edit site detection was highly consistent among individuals within each temperature condition, with 80–90% of sites detected in multiple individuals per condition (Figure 2B). Sites were also largely shared across temperatures, with less than 5% of sites detected exclusively at any one temperature (Figure 2C).

**Figure 2.**
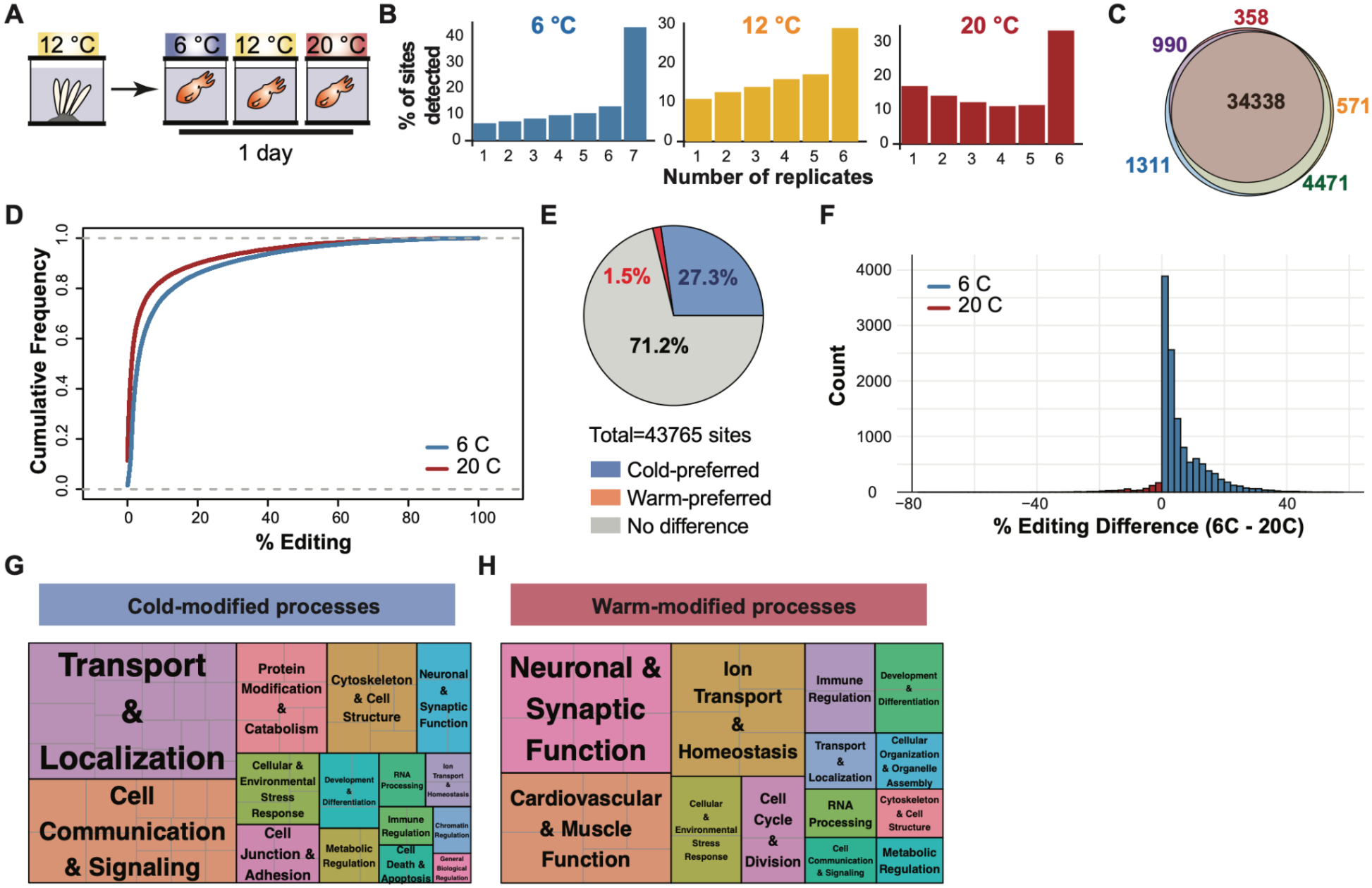
Temperature-sensitive recoding in Doryteuthis opalescens. **A**. Schematic overview of the temperature-exposure experiment. Egg casings were maintained at 12°C, and hatchlings were transferred to tanks maintained at 6°C, 12°C, or 20°C for 24 h before RNA and DNA sequencing. **B**. Percentage of edit sites detected in the indicated number of biological replicates within each temperature condition. Blue, 6°C; yellow, 12°C; red, 20°C. **C**. Venn diagram showing the number of edit sites detected in the three temperature conditions. **D**. Cumulative distributions of editing frequencies measured at 6°C and 20°C. Distributions were compared using a two-sided Wilcoxon test (p < 2.2e-16). **E**. Percentage of sites classified as cold-preferred (blue), warm-preferred (red), or not temperature-sensitive (grey). Temperature-sensitive sites were defined as having either a ≥2-fold change or ≥10% difference in editing frequency between 6°C and 20°C, with a significant t-test (p < 0.05) across biological replicates. **F**. Histogram of the difference in editing frequency between 6°C and 20°C for temperature-sensitive sites. Positive values indicate cold-preferred editing and negative values indicate warm-preferred editing. **G**. and **H**. Semantic similarity-based visualizations of enriched Gene Ontology biological process terms among genes containing at least one cold-preferred site (**G**) or at least one warm-preferred site (**H**), relative to the background set of all recoded genes. Enriched terms were identified by gene set enrichment analysis (GSEA; *P* < 0.01) and grouped according to semantic similarity. Complete lists of enriched terms and semantic groupings are provided in Tables S4-S7.

Despite overlap in the sites detected, editing levels varied substantially across temperatures. Editing levels at 6°C were significantly higher than at 20°C (Figure 2D). We defined temperature sensitive sites as displaying a minimum of two-fold or 10% difference in mean editing level between the 6°C and 20°C condition. Using these criteria, ∼30% of edit sites were classified as temperature sensitive. The extent of temperature responsiveness we observed is comparable to that reported in *Octopus bimaculoides*, where transcriptome-wide differences in RNA editing were reported in adult neural tissue following prolonged acclimation to 13°C or 23°C water^7^. Our results demonstrate that widespread changes in recoding can occur by 24 hours and are detectable at the whole-animal level, indicating that RNA editing responds rapidly and globally to environmental temperature in *D. opalescens*.

Consistent with previous observations^7^, temperature-sensitive sites were biased toward increased editing at lower temperatures (Figure 2E). Cold-preferred editing was substantially more prevalent, with ∼27% of sites showing higher editing in animals exposed to cold water compared to only ∼1.5% with higher editing levels in animals exposed to warm water. In addition, the magnitude of editing changes was greater for cold-preferred sites compared to warm-preferred sites (Figure 2F). GO enrichment analysis of genes harboring at least one cold-preferred or warm-preferred edit site revealed distinct biological process terms (Figure 2G-H, Tables S4-7). For example, cold-preferred editing was enriched in genes involved in transport and localization, whereas warm-preferred editing was enriched in genes involved in ion transport and synaptic function. This suggests that temperature-responsive editing may differentially target distinct biological processes. Together, these data provide a comprehensive view of temperature-responsive editing across the proteome, offering a resource to explore potential sites of functional modulation (Table S8).

### Recoding Explorer maps recoding sites to protein orthologs

To enable the broader use of our data, we developed a web-based platform called “Recoding Explorer” that maps recoding sites onto orthologous proteins. Users select a model species and enter a gene name (Figure 3A). Recoding Explorer then uses gene trees generated by OrthoFinder^21^ to identify *D. opalescens* transcripts in the same gene tree as the query (Figure 3B). For each transcript, recoding sites are displayed along the primary protein sequence with editing levels at 6 °C and 20 °C shown for direct comparison (Figure 3C). Predicted Pfam domains^22^ are also displayed along the sequence. Users can assess site conservation through two multiple sequence alignments: one spanning orthologs across a diverse phylogeny present in the gene tree, and another restricted to cephalopod sequences present in the gene tree (Figure 3D). Recoding Explorer also retrieves an AlphaFold-predicted structure^23^ of the queried model species protein and projects cephalopod recoding sites onto corresponding residues determined from the multiple sequence alignment (Figure 3E). Shannon entropy values are color-coded on the structure to visualize sequence variability at each alignment position. Finally, Recoding Explorer maps previously published recoding sites from six additional cephalopod species (*Octopus bimaculoides, Octopus vulgaris, Doryteuthis pealeii, Sepioloidiae lineolata, Sepia officialis*, and *Euprymna scolopes*)^24^ onto these structures to enable cross-species comparisons(Tables S9-14).

**Figure 3.**
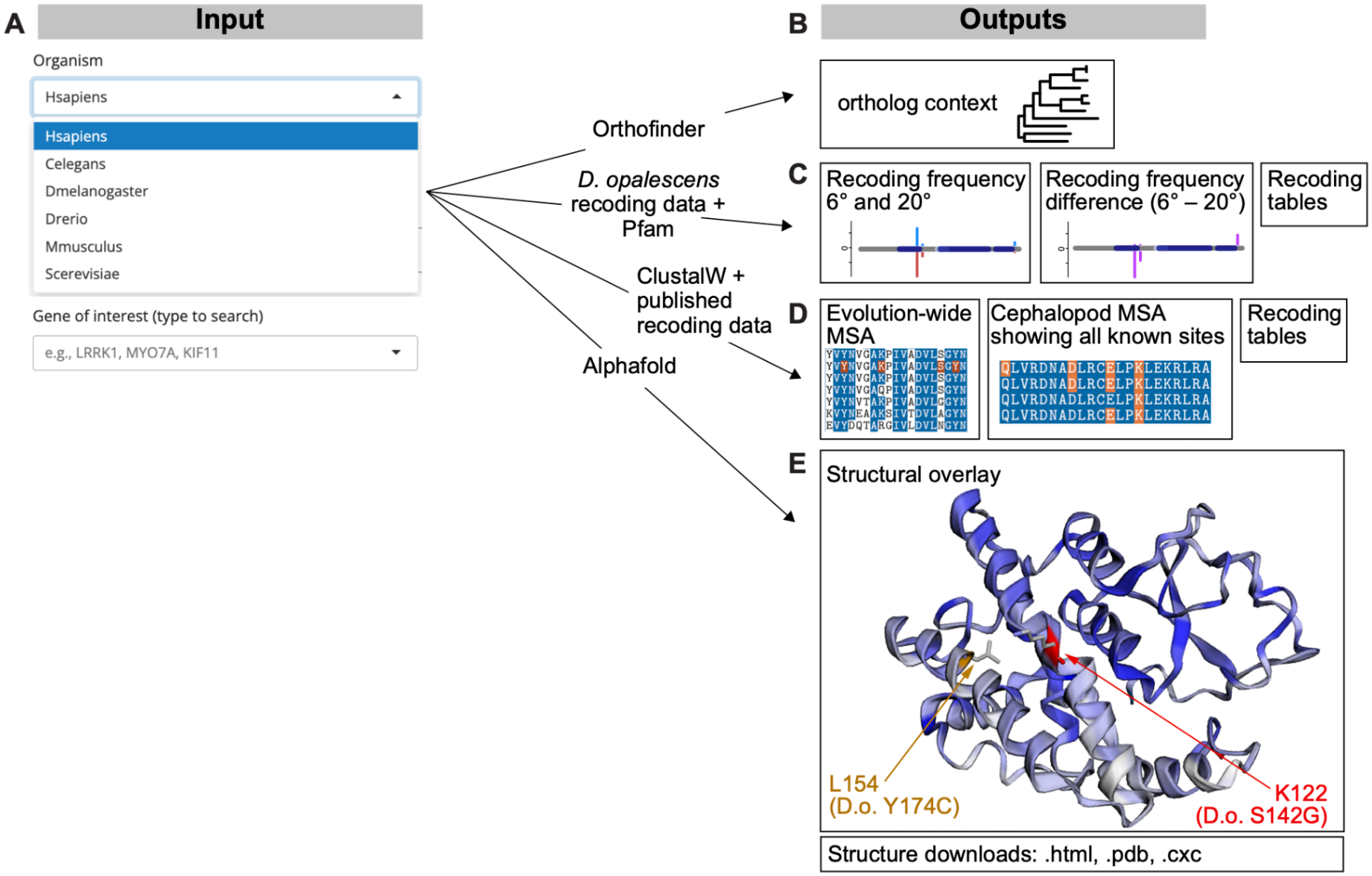
Overview of Recoding Explorer. **A**. User input interface. Users select a model organism and gene of interest. Supported model organisms include *Homo sapiens, Caenorhabditis elegans, Drosophila melanogaster, Danio rerio, Mus musculus*, and *Saccharomyces cerevisiae*. **B** to **E**. Outputs generated by Recoding Explorer. **B**. Ortholog tree for the gene of interest generated using OrthoFinder. **C**. Recoding sites and editing frequencies displayed on protein domain schematics. Tables containing recoding-site positions, predicted amino acid substitutions, and editing frequencies are available for download. **D**. Multiple-sequence alignments of proteins within the complete orthogroup or restricted to the included cephalopod species. Both the aligned sequences and the labeled MSA panels are available for download. **E**. Recoding sites mapped onto the AlphaFold structural model of the selected gene (*H. sapiens* GSTO2 shown here). Site colors indicate the cephalopod species selected by the user, or for D. opalescens as shown here, the frequency of editing [pink = low (<2%), orange = medium (2-10%), red = high (>10%)]. The blue color scale represents residue-level Shannon entropy calculated from the multiple-sequence alignment as a measure of sequence conservation. The annotated structure is also available for download as an interactive html file, as well as a pdb file for advanced manipulation and a cxc file containing commands for labeling recoded sites in UCSF ChimeraX^33^.

To illustrate how Recoding Explorer can prioritize residues of interest, we applied it to the conserved motor proteins kinesin and dynein, which coordinate intracellular transport in opposite directions along microtubules (Figure 4A). In the kinesin-1 heavy chain (KINH, here KIF5ABC), we identified 15 edit sites from our RNA-seq data that recode 12 residues (Figure 4B and C). These encompass previously identified residues in the motor domain, including three cold-preferred substitutions (Lys67Arg, Tyr77Cys, Asn117Asp) that we previously found to increase run distance and microtubule landing rate in single-molecule motility assays^6^. Our RNA-seq data identified additional cold-preferred recoding sites outside the motor domain, providing candidates for further investigation of temperature-dependent kinesin function. Because cargo transport depends on both kinesin and dynein motility, we next examined temperature-dependent recoding in the opposite polarity motor, cytoplasmic dynein-1 heavy chain-1 (DYNC1H1, here dynein)^25^. Recoding Explorer identified 29 recoding sites in dynein, 22 of which were cold-preferred (Figure 4D and E). Ten of these positions were conserved with human dynein, and four of these were also conserved with yeast (Figure 4D). Three of these positions (Asn3402, Ile3456, and Thr3657) have been previously implicated in regulating run distance^6,26^, raising the possibility that increased run distance may be a shared consequence of cold-associated recoding across microtubule-based motors.

**Figure 4.**
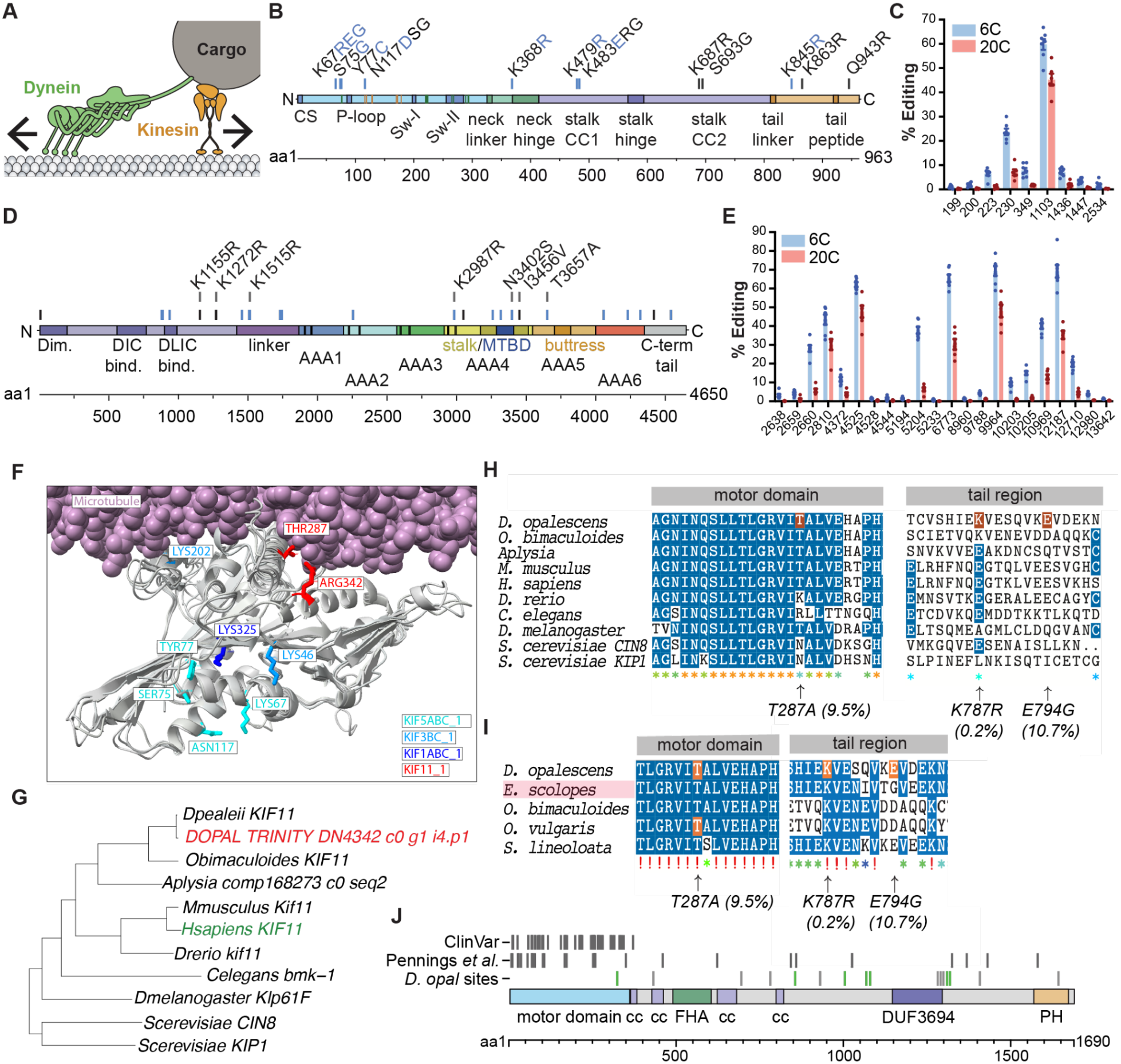
Recoding of microtubule motors, kinesin and dynein. **A**. Schematic of microtubule-based transport by kinesin and dynein. **B**. Recoded residues identified in the kinesin-1 heavy chain displayed on a protein domain schematic. Cold-preferred sites are shown in blue. **C**. Editing frequencies at 6°C and 20°C for the significantly cold-preferred kinesin sites shown in B. (p < 0.05, unpaired t-test). The corresponding nucleotide position is indicated for each site. **D**. Recoded residues identified in the cytoplasmic dynein 1 heavy chain 1, displayed on a protein domain schematic. Cold-preferred sites are shown in blue. Grey marks above indicate residues shared with both human and yeast dynein. **E**. Editing frequencies at 6°C and 20°C for the significantly cold-preferred dynein sites shown in D. (p < 0.05, unpaired t-test). The corresponding nucleotide position is indicated for each site. **F**. Structural overlay of the AlphaFold -predicted motor domains of the *D. opalescens* kinesins listed (grey). Sites are colored by kinesin, with cold-preferred sites in blues and the warm-preferred KIF11 sites in red. The microtubule is shown in purple (PDB ID: 9L7M). **G**. Ortholog tree of KIF11. **H**. Multiple sequence alignment showing recoded sites identified in the KIF11 motor domain and tail region. **I**. Multiple-sequence alignment of the KIF11 motor domain and tail region from different cephalopod species. **J**. Domain schematic of human KIF1A (NP_004312.2). Recoding sites identified in the *D. opalescens* KIF1A ortholog TRINITY_DN4820_c0_g1_i15.p1 are indicated; sites at residues conserved with human KIF1A are highlighted in green. Positions of pathogenic missense variants from ClinVar, and additional sites from (ref 31) are shown in grey.

While a single cytoplasmic dynein is used for minus-end directed transport, plus-end directed transport in the cytoplasm is carried out by several kinesins^27^. We therefore asked whether cold-associated recoding occurs at analogous positions in the motor domains of plus-end directed kinesins. Using Orthofinder, we identified 23 kinesin family orthologs in *D. opalescens*, representing 12 of 14 kinesin families (Figure S2A). These proteins were named according to their proximity in the gene tree to the nearest human ortholog (Figure S2B). We superimposed AlphaFold-predicted models of the motor domains from *D. opalescens* kinesin-1, -2, and -3 family proteins to examine the spatial distribution of editing sites (Figure 4F). Cold-preferred sites from several kinesins, including those in kinesin-1 described above, concentrated on one face of the motor domain, near the neck-linker docking region. Although the functional significance of this clustering remains unclear, it suggests that temperature-associated recoding may affect related structural features across kinesin families.

This analysis also revealed a notable exception. While most kinesins display predominantly cold-preferred editing, the kinesin-5 family member KIF11 (Eg5) shows striking warm-preferred editing (Figure S2C). KIF11 is highly conserved across eukaryotes (Figure 4G) and functions in mitosis to crosslink and slide microtubules apart, rather than in processive cargo transport^28^. We identified two highly warm-preferred sites in KIF11: Thr287Ala in the motor domain and Glu794Gly in the tail (Figure 4H). Thr287 lies on the microtubule-interacting face of the motor domain, opposite the cold-preferred sites in kinesins-1, -2, and -3 (Figure 4F). This site is also edited in *O. vulgaris*, although whether editing in this species is temperature-dependent is unknown because the collection temperature was not reported^5^. The tail domain site occurs at a conserved position across human, mouse, zebrafish, octopus and squid (Figure 4H,I). The temperate species *O. bimaculoides, O. vulgaris, D. opalescens*, and *S. lineolata* all genomically encode an acidic residue (Asp or Glu) at this position, and warm-preferred recoding in *D. opalescens* produces a Gly. Notably, the warm-water species *Euprymna scolopes* genomically encodes Gly at this position, matching the edited state in warm-acclimated *D. opalescens*, suggesting that this substitution may be functionally favored at higher temperatures.

Another application of this framework is to identify candidate functional residues beyond those implicated in disease. For example, pathogenic mutations in KIF1A are linked to hereditary spastic paraplegia and other severe neurological disorders, and these mutations generally cluster in the motor domain, where they disrupt ATPase activity or microtubule binding^29–31^. In contrast, the C-terminal regulatory and cargo-binding regions of KIF1A have relatively few disease-associated mutations. Eighteen of the nineteen recoding sites identified in the *D. opalescens* KIF1A ortholog lie outside the motor domain, including six residues conserved with human KIF1A (Figure 4J). None of these sites overlap with known disease-associated mutations. These sites therefore provide candidates for investigating other aspects of kinesin function beyond motility, such as cargo selectivity or autoinhibition, complementing insights from disease-associated variation.

## Discussion

Despite major advances in understanding how protein sequence relates to function, predicting functionally significant amino acid residues remains challenging^32^. This is particularly true for residues outside of catalytic or interaction domains that may contribute to subtle or context-dependent phenotypes. Moreover, systematic experimental approaches like mutational scanning are often impractical for large, complex proteins.

The extensive and dynamic RNA recoding observed in cephalopods offers a complementary “nature-guided” approach to identify amino acid substitutions that may modulate protein function in specific contexts. The editing dataset presented here offers a resource for studying temperature-responsive amino acid changes across the proteome. Built from whole-animal sequencing across multiple biological replicates, this dataset provides a comprehensive view of the *D. opalescens* editome.

The broader use of RNA recoding datasets has been limited by the time required to analyze them. To address this limitation, we developed Recoding Explorer, a web-based resource that allows users to explore widespread temperature-sensitive recoding in *Doryteuthis opalescens*. Recoding Explorer enables users to evaluate recoding site substitutions in the context of predicted domain architectures, sequence alignments, and predicted structures to help prioritize candidate residues in conserved proteins for functional investigation. Recoding Explorer provides these data in an easily downloadable format, to enable downstream analyses tailored to proteins of interest. As cephalopod editing datasets continue to grow, Recoding Explorer provides a foundation for translating these data into mechanistic insights.

---

**Figure S1.**
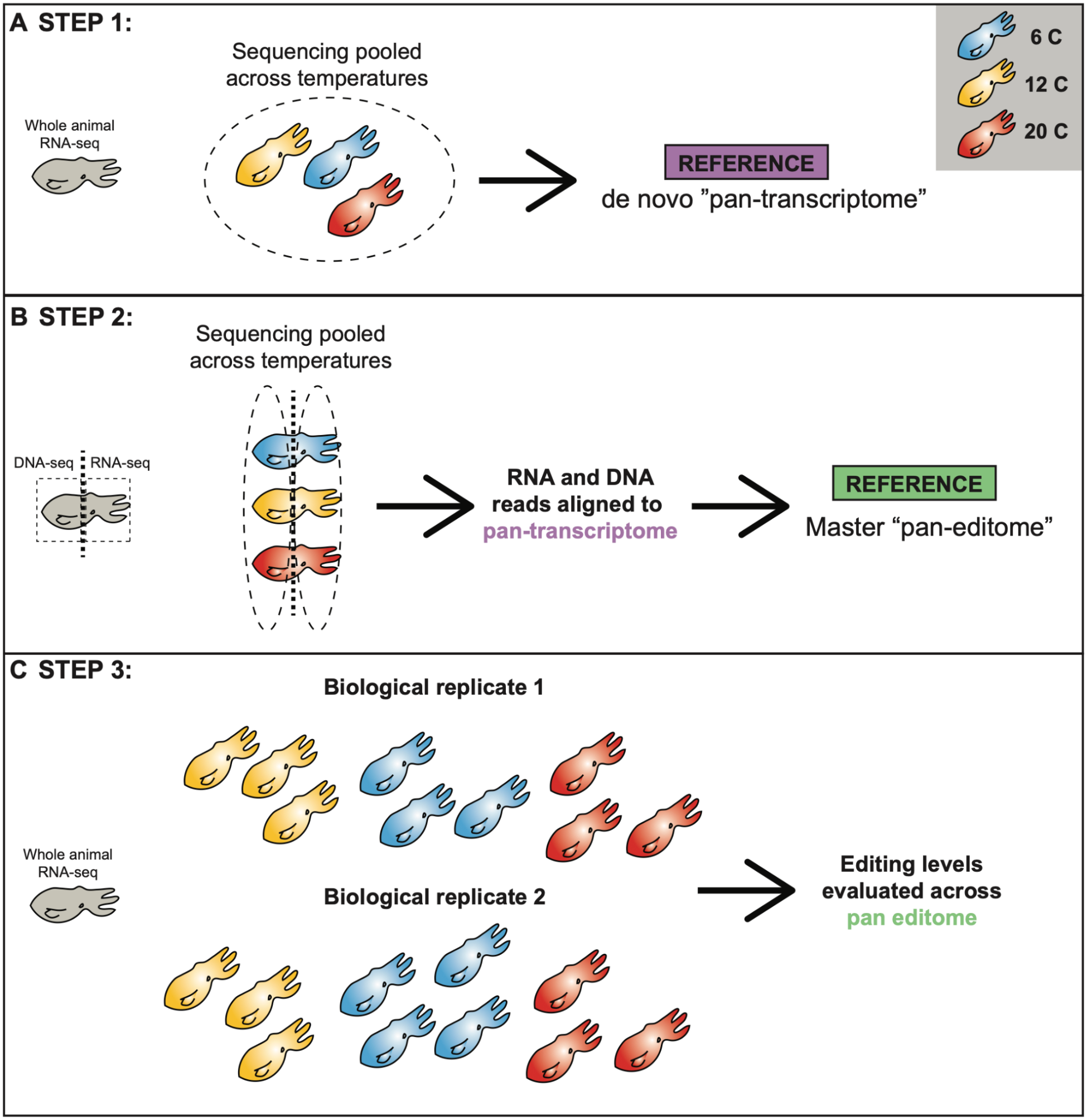
Overview of Editing Analysis Workflow. **A**. Step 1: Reference Transcriptome Assembly. To comprehensively capture the transcriptome across temperatures, we performed RNA sequencing on animals exposed to 6°C, 12°C, and 20°C water as described above, and pooled these data to generate a de novo transcriptome assembly. **B**. Step 2: Reference Editome Construction. To identify high-confidence editing sites, we conducted matched RNA and DNA sequencing on three individuals, one from each temperature condition, and aligned all reads to the assembled transcriptome. RNA-DNA mismatches with detected using REDItools with filtering criteria to construct a reference editome. **C**. Step 3: Temperature-Dependent Editing Analysis. To identify differentially edited sites, we sequenced 6-7 whole animals for each temperature, from two independent wild collections. Reads were aligned to the assembled transcriptome, and editing levels were quantified only at sites defined in the reference editome to enable robust comparisons across conditions.

**Figure S2.**
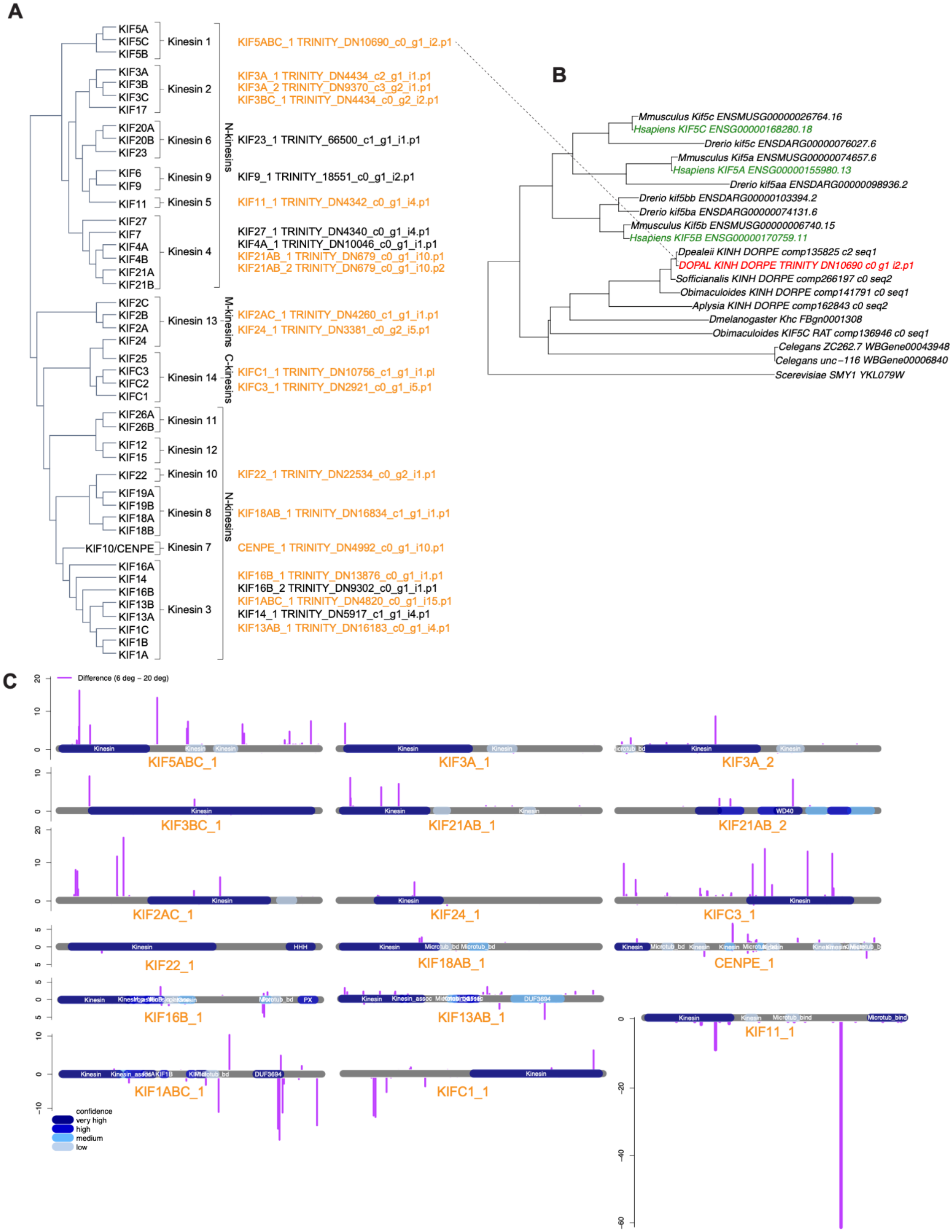
*D. opalescens* kinesin family orthologs. **A**. Phylogenetic tree of mammalian kinesin genes and their division into 14 families. For each family, the *D. opalescens* orthologs that were identified are shown, renamed to reflect the similarity. Names in black are genes that have no recoding present. **B**. Orthogroup tree from Recoding Explorer showing the *D. opalescens* gene found in the same orthogroup as human kinesin-1 family genes. **C**. For each *D. opalescens* kinesin gene an overview plot of recoding differences between 6°C and 20°C is shown.

## Acknowledgements

We wish to thank Donovan Ventimiglia at Johns Hopkins University for valuable input on the conceptualization of this resource and Phil Zerofski at the Scripps Institute for Oceanography at UC San Diego for collecting *D. opalescens* egg cases.

## Author Contributions

KJR and SRP conceived of the study. KJR performed experiments. KJR and MC analyzed the data. All authors wrote the manuscript.

## Materials and Methods

### Animals

*Doryteuthis opalescens* egg casings were collected off Scripps Pier (San Diego, CA) in August 2021 and May 2023 by Phil Zerofski (Head of Marine Collections, Scripps Institution of Oceanography, UC San Diego). Water temperature at collection depth was 12–13 °C. Egg casings were maintained in seawater tanks at 12–13 °C until hatching. Newly hatched animals were used for the temperature exposure experiments described below.

### Temperature exposure experiment

Egg casings were maintained at 12–13 °C and tanks were monitored for temperature stability. Newly hatched animals (less than 24 hours old) were transferred to tanks maintained at 6 °C, 12 °C, or 20 °C and held for 24 hours. Animals were then flash-frozen in liquid nitrogen and stored at −80 °C before RNA and DNA extraction.

### RNA and DNA extraction

Total RNA was extracted using the RNeasy Plus kit (Qiagen) and total DNA was extracted using the DNeasy Blood & Tissue kit (Qiagen), following the manufacturer’s protocols. For matched DNA/RNA from single individuals, animals were transected at the collar: RNA was extracted from the anterior portion and DNA from the posterior portion. For whole-animal RNA-seq, RNA was extracted from entire individuals.

### Library preparation and sequencing

A total of 25 libraries were sequenced through either the University of California, San Diego Integrated Genomics Core (IGC) or Novogene Inc. Total RNA quality was assessed by the sequencing facilities using an Agilent Bioanalyzer. Strand-specific mRNA libraries were prepared by the sequencing facilities and sequenced as paired-end 150 bp reads (PE150). Libraries generated at UC San Diego IGC were sequenced on an Illumina NovaSeq S4 flow cell, and libraries generated by Novogene Inc. were sequenced on an Illumina NovaSeq X. Matched DNA-seq libraries (from posterior tissue of the same individuals used for matched RNA-seq) were also sequenced as PE150 on an Illumina NovaSeq S4. See Supplementary Table 1 for sample metadata and sequencing metrics.

### Overview of Editing Analysis Workflow

Figure S1 shows a schematic overview of our multi-step analysis workflow.

#### Step 1. Reference Transcriptome Assembly

To comprehensively capture the transcriptome across temperatures, we performed RNA sequencing on animals exposed to 6°C, 12°C, and 20°C water as described above, and pooled these data to generate a de novo transcriptome assembly.

#### Step 2. Reference Editome Construction

To identify high confidence editing sites, we conducted matched RNA and DNA sequencing on three individuals, one from each temperature condition, and aligned all reads to the assembled transcriptome. RNA-DNA mismatches with detected using REDItools with filtering criteria to construct a reference editome.

#### Step 3. Temperature-Dependent Editing Analysis

To identify differentially edited sites, we sequenced 6-7 whole animals for each temperature, from two independent wild collections. Reads were aligned to the assembled transcriptome, and editing levels were quantified only at sites defined in the reference editome to enable robust comparisons across conditions.

### Reference Transcriptome assembly

A de novo reference transcriptome was assembled from pooled paired-end RNA-seq reads from one 6 °C, one 12 °C, and one 20 °C whole-animal sample. Reads were adapter- and quality-trimmed with fastp1 using [-q 25 -u 10 -l 50 -t 1 -x -y], and trimmed reads from all three temperatures were concatenated prior to assembly. Trinity (version 2.8.5)2 was run on the pooled data using default parameters. Assembly completeness was assessed using BUSCO3 (Galaxy server4). Transcript abundance was estimated by quasi-mapping pooled trimmed reads back to the Trinity assembly with Salmon5. Only transcripts with TPM > 0.2 were retained for downstream analyses. For each Trinity gene, the longest isoform was selected using the Trinity get_longest_isoform script to generate a non-redundant reference transcriptome.

Putative coding regions were predicted using TransDecoder (LongOrfs followed by Predict). Transcripts were functionally annotated with BLASTX of transcripts and BLASTP of predicted proteins against the UniProt SwissProt database6 (maximum 1 target; E-value < 1e−6), and HMMER domain searches against Pfam-A using hmmscan7. Trinotate was run on the Galaxy server to integrate annotation outputs into a final annotation table.

### Reference Editome Construction

Animal-matched DNA-seq and RNA-seq reads from each temperature (6 °C, 12 °C, 20 °C) were trimmed with fastp using [-q 25 -u 10 -l 50 -t 1 -x -y]. Trimmed paired-end reads were aligned to the reference transcriptome with bowtie28 using default local alignment parameters [--local] (Langmead and Salzberg 2012). SAM files were converted to BAM with samtools9, and alignments were filtered by mapping quality to retain reads with MAPQ ≥ 2 [samtools view -q 2]. Filtered BAMs were coordinate-sorted [samtools sort], and temperature-specific BAMs were merged across temperatures for the DNA and RNA alignments [samtools merge], followed by BAM indexing [samtools index].

RNA editing was quantified using REDItools V210. RNA BAMs were processed with REDItools using a base-quality threshold of -bq 30. DNA BAMs were processed in DNA mode (--dna) using the same base-quality threshold (-bq 30) providing the RNA table as input (REDItools -B) to ensure consistent site evaluation. RNA and DNA tables were integrated using annotate_with_DNA.py to produce a combined per-site table.

Candidate editing sites were retained if they met the following criteria: ≥ 10 RNA reads covering the site, ≥ 5 invariant DNA reads at the site, editing level ≥ 0.1%, and ≥ 3 reads supporting the edited (variant) base. To reduce false positives from multivariant sites, positions with a substantial secondary non-reference variant were removed by requiring the secondary variants to have ≤ 0.1% of the read support of the primary variant. Sites were then annotated as nonsynonymous or synonymous using predicted ORF coordinates. Codon identities and putative amino-acid substitutions were annotated for downstream analyses.

### Temperature-dependent editing analysis

For temperature-specific analyses, RNA-seq reads from whole animals exposed to each temperature condition were trimmed with fastp [-q 25 -u 10 -l 50 -t 1 -x -y] and aligned to the assembled reference transcriptome with bowtie2 using local alignment default parameters. Alignments were converted to BAM, filtered to retain reads with MAPQ ≥ 2 [samtools view -q 2], and coordinate-sorted with samtools. RNA editing levels were then quantified with REDItools V2 [-bq 30], Editing levels were only quantified at sites defined in the reference editome to enable robust comparisons across temperature conditions.

### GO enrichment analyses and visualization

GO enrichment^11,12^ was performed at the gene level on genes containing ≥1 nonsynonymous editing site with >1% editing in at least one sample. “Cold-preferred” genes were defined as those containing ≥1 site with higher editing at 6 °C than 20 °C by either ≥10 percentage points or ≥2-fold, and significant by an unpaired two-sided Student’s t-test across biological replicates; “warm-preferred” genes were defined analogously (higher at 20 °C than 6 °C).

GO term enrichment (Biological Process) was assessed in R using GOstats/GSEABase hypergeometric tests (p-value < 0.01) with GO graph conditioning enabled [conditional=TRUE] to account for GO hierarchy and reduce redundancy among parent and child terms. Nonsynonymous edited genes were tested for enrichment relative to the full transcriptome background, and cold- and warm-preferred gene sets were tested relative to the background of all nonsynonymous edited genes. Over-represented terms were filtered to retain GO categories supported by ≥2 genes in the test set and with background gene set size ≥5. Custom treemap visualizations were made using REVIGO^13^ to reduce redundant terms. For clarity, REVIGO cluster labels were replaced with manually curated functional category labels while retaining the REVIGO-selected terms and their original box sizes; custom categories were used only for visualization and did not affect statistical testing or GO term selection. See Supplementary Tables 2 through 4.

### Figures and statistical analyses

All visualizations and statistical analyses were performed in R (base graphics and ggplot2). Differences in editing-level distributions between groups (synonymous vs nonsynonymous sites and 6 °C vs 20 °C) were assessed using two-sample Kolmogorov–Smirnov tests and Wilcoxon rank-sum (Mann–Whitney U) tests.

### Web application implementation

Recoding Explorer was implemented as an interactive web application using R Shiny with the bslib framework for responsive layout, card-based layout and is hosted on shinyapps.io. The interface consists of (i) organism and gene input controls, with searchable gene menu populated from the orthogroup table, (ii) dynamically generated plot cards with download buttons, (iii) embedded viewers for multiple sequence alignment PDFs, and (iv) an embedded interactive 3D structure viewer. To limit server load on shared hosting, sessions are closed after 5 minutes of inactivity, with a warning displayed 60 seconds beforehand.

### Ortholog identification

Orthologs were identified with OrthoFinder version 2.5.5^14^ from eleven proteomes: six model organisms (human, mouse, zebrafish, fly, worm and yeast), the unedited *D. opalescens* proteome predicted by TransDecoder, three other coleoid cephalopods (*Octopus bimaculoides, Sepia officinalis, Doryteuthis pealeii*) and the gastropod *Aplysia californica*. For the model organisms, coding sequences were downloaded from Ensembl and restricted to protein-coding transcripts with a gene symbol and no ambiguous bases. One isoform per gene was selected using the UCSC knownCanonical list (human, mouse) or the SGD canonical list (yeast), or the longest coding sequence where no canonical list was available (zebrafish, fly, worm).

Sequences were translated with the standard genetic code, except that mitochondrially encoded genes of human, mouse and yeast were translated with the corresponding mitochondrial code. Cephalopod and *Aplysia* proteomes were derived from published transcriptomes^15^ by translating the annotated ORF of the longest transcript per gene. Headers were standardized to <Organism><Gene symbol><Transcript ID>. OrthoFinder was run with gene trees inferred from multiple sequence alignments (-M msa). Orthogroups were retained only if they contained a *D. opalescens* sequence and at least one other species; this table determines the *D. opalescens* ortholog(s) matching the user’s input, and only genes with a *D. opalescens* ortholog appear in the gene selection menu.

### Visualization of temperature-dependent recoding along protein sequence

For each *D. opalescens* ortholog identified, Recoding Explorer generates two overview plots along the protein sequence: the mean editing frequency at 6°C (seven replicates) and 20°C (six replicates), plotted above and below the backbone respectively, and the difference between them (6 °C − 20 °C). To convey confidence in per-site frequencies, bar transparency is scaled by read depth in four steps (<500, 500–2,500, 2,500–5,000, >5,000 reads). Where several nucleotide edits fall within the same codon, only the substitution with the highest overall editing frequency is plotted; all are retained in the downloadable tables. Plot titles give the query organism and gene, the Trinity peptide identifier of the *D. opalescens* ortholog, and its Trinotate-assigned UniProt match, and the TransDecoder ORF status (complete, 5′ partial or 3′ partial) is noted on each plot. When an orthogroup contains multiple *D. opalescens* orthologs, each receives its own overview plots, but the ortholog with the most recoding sites is used for the downstream alignment and structure analyses. Each plot can be downloaded as a PDF.

Protein domain context was determined by searching predicted protein sequences against the Pfam-A profile hidden Markov model database using hmmscan from the HMMER suite with default parameters. Domain calls were filtered in two steps. First, overlapping calls were resolved by ranking hits by E-value and then accuracy and discarding any hit overlapping a higher-ranked hit by more than 50% of the shorter segment. Second, low-confidence calls (accuracy ≤ 0.5 or E-value > 0.01) were removed. Retained domains are drawn along the protein backbone using their alignment coordinates and colored by confidence (very high: accuracy ≥ 0.9, E-value < 0.001; high: accuracy ≥ 0.8, E-value < 0.001; medium: accuracy ≥ 0.7, E-value <0.001; low: otherwise). For readability, labels of identical domains whose boundaries fall within 50 residues of each other are consolidated into one. The same filtered domains are drawn above the multiple sequence alignments described below.

Three files accompany the plots for download: a FASTA file of the *D. opalescens* ortholog peptide sequences; a summary table listing, for every site in every ortholog, the amino acid substitution, overall editing frequency, RNA and DNA read support, and the mean, standard deviation and read depth at each temperature; and a full table giving the per-replicate nucleotide counts for all 19 samples.

### Orthogroup context visualization

When available, Recoding Explorer displays the OrthoFinder gene tree for the orthogroup containing the selected *D. opalescens* ortholog, retrieved on demand from an SQLite database of Newick strings generated from OrthoFinder Resolved_Gene_Trees outputs and plotted with the ape package. Tip labels follow the naming convention <Organism> <Gene name or UniprotID> <Transcript ID>, and are colored to highlight the user’s organism (green), *D. opalescens* sequences (salmon), and the specific *D. opalescens* ortholog selected for downstream analyses (red). The tree can be downloaded as a PDF.

### Multiple sequence alignments and cephalopod recoding

Two multiple sequence alignments are precomputed for every orthogroup containing a recoded *D. opalescens* ortholog and retrieved on demand by Recoding Explorer. Both are generated in R with the Bioconductor msa package using ClustalW with default parameters and rendered to PDF with msaPrettyPrint (TeXshade). Alignments are centered on the *D. opalescens* ortholog with the most recoding sites: its recoded residues are shaded orange and annotated below the alignment with the edited amino acid and overall editing frequency, and its Pfam domains (filtered as described above) are drawn above the alignment. Where several nucleotide edits fall in the same codon, only the highest-frequency substitution is shown. Recoded residues of other *D. opalescens* orthologs in the orthogroup are shaded apricot without annotation. To stay within TeX memory limits, no alignment displays more than 51 sequences, and for alignments exceeding 5,000, 10,000 or 15,000 columns this is reduced to 21, 11 or 7 sequences, so the user’s query sequence is occasionally omitted.

The evolution-wide alignment uses the full orthogroup from the ten-proteome OrthoFinder analysis, with sequences ordered as in the gene tree. The cephalopod alignment uses a separate OrthoFinder analysis of *D. opalescens* and six additional coleoid cephalopods (*Doryteuthis pealeii, Euprymna scolopes, Octopus bimaculoides, Octopus vulgaris, Sepioteuthis lineolata, Sepia officinalis*), whose recoding data and reference transcriptomes were from (Shoshan et al 2021)^16^ and were annotated with TransDecoder, BLAST against UniProt SwissProt, hmmscan against Pfam-A and Trinotate as described for *D. opalescens*. In the cephalopod alignment all nonsynonymous sites from every species are highlighted, and a table listing every site by alignment column, species, substitution and frequency is available for download. If the most-edited *D. opalescens* transcript is not a member of any cephalopod orthogroup, the cephalopod alignment of a sibling *D. opalescens* transcript from the same full orthogroup is shown instead. Details for all orthologs and temperatures are available in the downloadable summary and full tables.

### Calculation of Shannon entropy

Protein sequences belonging to each orthogroup were aligned using ClustalW using the R package msa, with sequences retained in their input order. Stop characters were removed before alignment. Shannon entropy^17^ was calculated independently for each column of the multiple-sequence alignment based on the frequency of each amino acid observed at that position. For each amino acid, its frequency relative to non-gap residues at that column was multiplied by its base-2 logarithm; these values were summed across all amino acids and multiplied by negative one. Alignment columns were analyzed only when at least 50% of sequences contained an amino acid at that position. Positions below this coverage threshold were assigned no entropy value. Entropy scores were mapped to residue positions in each protein by excluding alignment gaps from the sequence of interest and were rounded to three decimal places. Lower Shannon entropy values indicate greater amino acid conservation, with a value of zero indicating complete conservation among the sequences represented in the alignment at that position.

### Structure retrieval, conservation coloring, and interactive visualization

For the user organism’s protein, Recoding Explorer retrieves a predicted model from the AlphaFold Protein Structure Database via protti^18^ (modified to work after the October 2025 AlphaFold update: https://github.com/mtcouvi/protti). Because every annotation drawn on the structure is numbered against the query (Ensembl) translation, the UniProt accession is accepted only if its sequence length matches that translation exactly; when no canonical entry matches, UniProt isoforms are checked for a matching sequence or length. Predicted models are preferred over PDB-deposited structures because they are numbered in sequence coordinates, cover every residue, and are uniform across genes and organisms, whereas deposited entries resolve only ordered regions and differ in construct boundaries, mutations, tags and chain composition. In an audit of the 123 human proteins in the resource that exceed the AlphaFold length limit, only 53% had a usable deposited entry, and the matched chain covered a median of 13% of the query sequence.

AlphaFold DB does not model sequences longer than approximately 2,700 residues, which excludes large cytoskeletal, motor and scaffolding proteins such as DYNC1H. For these, Recoding Explorer falls back to an experimental structure. Candidate entries are retrieved from the PDBe best-structures API, which ranks entries mapped to the accession by coverage, resolution and quality, and coordinates are downloaded from RCSB. Because the documented mapping between author and UniProt numbering is not always reliable, the correspondence is instead determined from residue identities: for each chain, the numbering offset that maximizes identity to the query is found (solved per contiguous run where numbering is discontinuous) and accepted only above 90% identity. The best-matching chain is renumbered into query coordinates and written as a single chain, so that residue numbers in the displayed model are positions in the query translation and all downstream annotation is identical for predicted and experimental models. Unresolved positions are absent, recoding sites falling there are omitted and counted; then the entry, chain, method, resolution, mapped residue count and identity are reported in the structure card. Because PDBe ranking is recomputed as structures are deposited, the entry selected for a given protein may change over time. If no candidate yields an alignable chain, an error message is displayed in place of the structure.

Residue-level conservation is incorporated by embedding the precomputed per-residue Shannon entropy values (see above) in the B-factor field, propagated to all atoms of each residue and assigned by residue number. Positions with no entropy estimate are given a negative sentinel value and drawn grey, distinguishing them from highly variable positions at the light end of the gradient. Structures are rendered interactively with r3dmol^19^: the cartoon is colored by a blue-to-white entropy gradient, the first and last modelled residues are highlighted, and recoded residues are shown with the unedited user-organism side chain and labeled with the corresponding *D. opalescens* substitution.

To place cephalopod recoding sites on the structure, an orthogroup alignment is computed on demand with ClustalW and non-gap columns of the D. opalescens sequence are projected onto the user organism’s sequence. Sites from the six other cephalopod species are first projected onto the *D. opalescens* residue through the cephalopod-only orthogroup alignment and then onto the user organism as above. Each species can be toggled on or off, with D. opalescens shown by default and colored by overall editing frequency (low: <2%, medium: 2–10%, high: >10%); other species have distinct colors, and residues recoded in two or more displayed species are colored magenta with a combined label. The interactive widget (HTML), the annotated PDB file, and a ChimeraX bundle are available for download. The bundle contains the coordinates, a command script reproducing the coloring and labels with named selections and toggles, a per-residue editing-frequency attribute file, and the site table; only D. opalescens sites are included in the bundle.

### AlphaFold modeling of D. opalescens kinesin motor domains

To compare the positions of recoding sites across kinesin families (Figure 4F), the first 400 amino acids containing the motor domains of each of the D. opalescens kinesin orthologs were modeled as monomers on the AlphaFold Server (AlphaFold 3) (ref) with default settings. Models of a representative kinesin-1 (KIF5ABC_1), kinesin-2 (KIF3BC_1), kinesin-3 (KIF1ABC_1) and the kinesin-5 KIF11_1 were superimposed on KIF5ABC_1 using the matchmaker command in UCSF ChimeraX (https://www.rbvi.ucsf.edu/chimerax), together with the kinesin-2–microtubule structure PDB 9L7M with its kinesin chain removed. Kinesin peptides were subsequently trimmed at the ends to retain only their motor domain portions. Recoding sites with mean editing above 1.5% at 6°C or 20°C were annotated. Molecular graphics were produced with UCSF ChimeraX.

